# Sex Differences in Fentanyl Reward Learning and Recruitment of Ventral Tegmental Area Dopamine Neuron Subpopulations

**DOI:** 10.64898/2026.12.14.773991

**Authors:** Krystal Flores-Felix, Bridget Asare-Owusu, Nandani Sharma, Cassie Nelson, Star Fernandez, Isaiah A. Williamson, Barbara Juarez

## Abstract

Activity of ventral tegmental area (VTA) dopamine neurons projecting to the nucleus accumbens (NAc) and dopamine signaling in subregions of the NAc contribute to opioid reward learning and the progression of opioid-use disorders. Recent studies have identified differential recruitment of functionally distinct VTA dopamine subpopulations in response to heroin and morphine. However, fentanyl effects on these subpopulations in males and females remain understudied. Here, we investigated sex differences in opioid reward learning, activity recruitment of VTA dopamine subpopulations, and their modulation via mu-opioid receptor (MOR) activation. Male and female mice develop a fentanyl conditioned place preference (CPP) to 0.2 mg/kg fentanyl, yet only males form a CPP at a lower dose (0.05 mg/kg). Using an established genetic approach to isolate VTA dopamine subpopulations that project to the NAc core (corticotropin-releasing hormone receptor type 1 high-affinity, *Crhr1*_VTA_) or the NAc medial shell (cholecystokinin, *Cck* _VTA_), we found that a single 0.2 mg/kg fentanyl injection selectively activated the *Cck*_VTA_ dopamine subpopulation in male and female mice. At 0.05 mg/kg fentanyl, this subpopulation-specific activation was specific to only males. Electrophysiological recordings revealed differential MOR-mediated reduction of inhibitory tone on VTA subpopulations. MOR activation decreased both the frequency and amplitude of spontaneous inhibitory postsynaptic currents (sIPSCs) in *Cck*_VTA_ neurons but decreased only sIPSC frequency in *Crhr1*_VTA_ neurons. Together, these findings demonstrate sex-specific sensitivity in opioid reward learning and identify distinct patterns of fentanyl-induced recruitment and MOR-mediated regulation across VTA dopamine subpopulations.

**Significance Statement:** In the past, our understanding about the effect of opioids on the reward circuitry was based almost exclusively on studies in male subjects and on the idea that VTA dopamine neurons were homogenous in response and function. Recent studies have begun to include female subjects in their analysis, but also the field has uncovered that VTA dopamine neurons are heterogeneous and that this diversity of response and function might be related to the projection targets of these neurons. In the present study, our data suggest different sensitivities to fentanyl reward and subpopulation-specific recruitment of VTA dopamine subpopulations after opioid exposure that could be driven by different opioid-sensitive inhibitory tone.

## Introduction

Opioid use disorders (OUDs) are a major public health crisis (Compton and Jones, 2019), characterized by the inability to control drug intake, compulsion to seek and take drugs, and development of negative emotional states (Koob, 2021). Opioids have been used as analgesics yet have high misuse liability because of their strong hedonic effects (Comer et al., 2012). In the past decade, synthetic opioids, particularly fentanyl, appeared in the illicit drug market (Alipio et al., 2021; Montemarano et al., 2025; *Provisional Drug Overdose Death Counts*, 2025). Recent clinical and preclinical studies have uncovered a marked sex difference in many aspects of OUD prevalence and opioid reward processing (Green et al., 2009; Lev-Ran et al., 2013; Marsh et al., 2018; McHugh et al., 2021). While more men are diagnosed with OUDs, women progress faster to an addictive state after fewer exposures to drugs than men (Hernandez-Avila et al., 2004; McHugh et al., 2021). Furthermore, females show greater severity of substance use disorders than men despite having fewer exposures to drugs (Back et al., 2011a, 2011b; Concato et al., 2024; Hernandez-Avila et al., 2004). Consistent with clinical studies, preclinical findings have demonstrated that female rats show a faster progression from binge use to severe opioid use and worse negative affect during withdrawal and abstinence periods when compared to male rats (Bakhti-Suroosh et al., 2021; Towers et al., 2024, 2022). These sex differences underscore the need to understand whether neural circuits involved in OUDs are differentially recruited in male and female subjects.

The ventral tegmental area (VTA) is a brain region important in the progression of substance use disorders, including OUDs, due to its role in reward and drug-induced plasticity (Doyle and Mazei-Robison, 2021; S. Johnson and North, 1992; Klitenick et al., 1992; Mazei-Robison and Nestler, 2012). The VTA is a heterogeneous brain region, composed largely of dopamine neurons, followed by inhibitory GABAergic neurons, and a lesser number of glutamatergic neurons (Nair-Roberts et al., 2008; Wang et al., 2023). In the past, opioid exposure has been reported to activate VTA dopamine neurons (Georges et al., 2006; Gysling and Wang, 1983; Zhang et al., 2008), while also increasing dopamine release in the nucleus accumbens (NAc) (Di Chiara and Imperato, 1988; Fox et al., 2017; Pothos et al., 1991). The canonical mechanism of opioid action on VTA dopamine neuron activity is through disinhibition (Fields and Margolis, 2015; S. Johnson and North, 1992). Opioids activate mu opioid receptors (MORs) on local GABA neurons and GABA terminals from extrinsic sources synapsing on VTA dopamine neurons to cause inhibition of GABA signaling and increased firing of dopamine neurons (Jalabert et al., 2011; Klitenick et al., 1992; Matsui et al., 2014). The opioid-mediated disinhibition of VTA dopamine neurons results in an increase in dopamine release in downstream brain regions like the NAc, a brain region critical in associative learning and motivation (Fields and Margolis, 2015; Fox et al., 2017; Pothos et al., 1991; Vander Weele et al., 2014). VTA dopamine projections to the NAc and opioid-induced dopamine increase have been extensively studied in the past; however, these studies did not account for VTA neuronal heterogeneity within dopamine neurons (Di Chiara and Imperato, 1988; Gysling and Wang, 1983; S. Johnson and North, 1992; S. W. Johnson and North, 1992; Matthews and German, 1984). Subsequent studies have found differential activation profiles of VTA dopamine subpopulations to opioids (Di Chiara, 2002; Di Chiara et al., 2004; Doyle and Mazei-Robison, 2021; Lammel et al., 2014, 2011; Margolis et al., 2014; Simmons et al., 2019). Thus, it is critical to determine if opioids act on VTA dopamine neuron subpopulations in a uniform or distinct manner.

In this study, we aimed to elucidate how fentanyl impacts opioid reward learning in male and female mice and whether distinct VTA dopamine subpopulations that project to subregions of the NAc are differentially recruited by fentanyl. To identify VTA dopamine neuron subpopulations, we used a genetic strategy to isolate two dopamine subpopulations that project to functionally distinct parts of the NAc, the core and the medial shell (NAc mShell). VTA dopamine neurons that project to the NAc core express corticotropin-releasing hormone type 1 high-affinity receptor 1 (*Crhr1*) while VTA dopamine neurons that project to the NAc mShell express the neuropeptide cholecystokinin gene (*Cck*) (Elum et al., 2024; Heymann et al., 2020). In the context of natural reward, these subpopulations have been described to participate synergistically while maintaining leading roles in facilitation of instrumental response acquisition and motivation to obtain food reward. We used this genetic strategy to profile how fentanyl recruits these VTA dopamine neurons, and to determine whether MOR-mediated disinhibition is uniform or distinct across these subpopulations.

## Materials and methods

### Animals

Male and female 7- to 10-week-old C57BL/6J, *Cck*-cre, and *Crhr1*-cre mice were maintained on a 12-hour light/dark cycle with *ad libitum* access to food and water. C57BL/6J wild-type mice were obtained from Jackson Laboratories (Bar Harbor, ME; SN: 000664). *Cck*-cre mice (JAX: 012706) and *Crhr1*-cre mice (University of Washington) were bred in-house. All mice were housed two to five per cage. All experiments and procedures adhered to the Guide for the Care and Use of Laboratory Animals and were approved by the Institutional Animal Care and Use Committee at the University of Maryland School of Medicine.

### Conditioned place preference (CPP) for fentanyl

This fentanyl CPP assay was adapted from previously published protocols (Montemarano et al., 2025, 2026b). C57BL/6J mice were habituated to the behavioral room for one hour before experiments. A biased CPP for fentanyl was performed in a rectangular CPP arena (42 cm x 21 cm) consisting of two contextually distinct chambers. One side of the chamber had black and white stripes on the wall, and the other had black dots on the walls; the flooring was either textured or smooth. In this biased paradigm, fentanyl was paired with the least-preferred chamber of the arena during the pre-test. This 5-day behavioral paradigm started with Day 1 (pre-test) to determine initial preferences, Days 2-4 (conditioning days), and Day 5 (post-test) to determine final preference. During the pre-test on Day 1, innate preference behaviors for chambers of the arena were determined, and mice were randomly sorted into paired chambers, which were counterbalanced. Mice that spent less than 35% or more than 65% on either side during pre-test were excluded from the study as *a priori* criteria. Conditioning Days 2-4 consist of a morning and an afternoon session. In the morning session, saline, a neutral stimulus, was paired in one chamber of the arena (CS-) for all groups. In the afternoon session, the drug stimulus (0.2 mg/kg or 0.05 mg/kg of fentanyl for the experimental group or saline for the control group) was paired with their least-preferred chamber side of the arena (CS+) via an intraperitoneal (I.P.) injection. On Day 5, we performed a post-test where mice were allowed to freely explore both chambers of the whole arena. All sessions lasted 20 minutes. For all sessions, live animal tracking was performed using ANY-maze (Stoelting Co.), and locomotion and time spent in each chamber of the arena during pre- and post-test were tracked. Calculations of percent (%) preference for each chamber (100*(time spent in chamber/total time of session) and CPP score for time (post-test total time spent in CS+ chamber/pre-test total time spent in CS+ chamber) and preference (post-test% preference for CS+ chamber/ pre-test% preference in CS+ chamber) were performed post hoc.

### Stereotaxic cranial microinjections

*Crhr1*-Cre or *Cck*-Cre mice were anesthetized with isoflurane for induction and then fixed onto a stereotaxic frame (Stoelting Co.) with continuous isoflurane anesthesia. The VTA was targeted using the following coordinates in millimeters relative to bregma: anterior/posterior: -3.4; medial/lateral: ±0.5; and dorsal/ventral: -4.8 to -4.4. A five μL Neuros Hamilton syringe (World Precision Instruments) with a 33-gauge metal needle was used to bilaterally infuse 500 nL of AAV1-EF1a-FLEX-eYFP (University of Maryland School of Medicine Viral Core) for cFos quantification experiments and electrophysiology recordings or AAV1-FLEX-synaptophysin-mRuby virus for assessing VTA dopamine subpopulation projection targets at a rate of 250 nL/min. Following the infusion, the needle was kept at the injection site for seven minutes and then slowly withdrawn. For robust viral expression, viral infusions occurred at a minimum of two weeks prior to cFos or electrophysiology experiments and four weeks for projection target validation.

### Exposure to fentanyl in naive mice for cFos labeling

After sufficient viral expression, *Crhr1*-Cre or *Cck*-Cre mice were randomly assigned to a saline (control) group or fentanyl (0.2 mg/kg or 0.05 mg/kg) group. Mice were weighed, received a single I.P. injection, and then were gently returned to their home cage. After 90 minutes, mice were anesthetized and perfused with ice-cold PBS and 4% paraformaldehyde. Brains were removed and kept in fixative for 24 hours, followed by at least 24 hours in 30% sucrose before cryosectioning brain sections with VTA at 30 μm (Leica 1850). Sections were stored free-floating in PBS containing sodium azide until immunohistochemistry could be performed.

### Immunohistochemistry and microscopy

For immunohistochemistry, sections underwent three ten-minute washes with Tris-buffered saline (TBS), blocked with normal donkey serum in TBS-Triton for at least 30 min, and then were incubated overnight at 4°C in blocking solution containing primary antibodies: chicken anti-GFP (1:10000 Abcam), rabbit anti-c-Fos (1:2000, Abcam) and mouse anti-TH (1:2000, Sigma). The next day, sections were incubated for one hour in secondary antibodies: anti-chicken A488 (1:1000 Jackson Immuno), anti-rabbit Cy3 (1:500, Jackson Immuno) and anti-mouse A647 (1:500, Jackson Immuno). Antibodies were washed off, and slices were mounted onto microscope slides. Slides were cover-slipped with DAPI Fluoromount-G (Southern Biotech). Images were collected on an SP8 confocal microscope (Leica Microsystems) at 20x magnification. QuPath (XXX Bankhead, P. et al. PMID: 29203879) was used for cell detection using DAPI, identifier classification (eYFP for *Cck* or *Crhr1* cell type, TH, and cFos), and outputs were exported and quantified using custom Python code. Data were used to determine % of cFos in eYFP+(*Crhr1*_VTA_ or *Cck*_VTA_ labeled):TH+ neurons and then data were normalized to saline conditions within sex.

### Patch-clamp electrophysiology to measure spontaneous inhibitory postsynaptic currents (sIPSCs)

Recordings were modified from previously performed procedures (Elum et al., 2024). VTA horizontal sections (200 μm) were prepared in a filtered sucrose cutting solution (sucrose 194 mM, NaCl 30 mM, KCl 4.5 mM, MgCl_2_ 1 mM, NaHCO_3_ 26 mM, NaH_2_PO_4_ · H_2_O 1.2 mM, glucose 10 mM). Sections were then incubated at 32°C for 30 minutes in a HEPES-aCSF solution (NaCl 92 mM, KCl 2.5 mM, NaH_2_PO_4_ · H_2_O 1.25 mM, NaHCO_3_ 30 mM, HEPES 20 mM, glucose 25 mM, thiourea 2 mM, Na-ascorbate 5 mM, Na-pyruvate 3 mM, CaCl2 2 mM, MgSO_4_ · 7H_2_O, mOsm 305 ±5) and then left at room temperature in the same solution for an additional 30 minutes. Sections remained in the HEPES-aCSF solution until transferred to the recording bath. Whole-cell patch-clamp recordings were acquired using the Axopatch 700B amplifier (Molecular Devices) at a sampling frequency of 10 kHz and filtering at 2 kHz. eYFP-positive cells were visualized using fluorescence and recorded with electrodes with a resistance of 3-4 MΩ. The recording aCSF (NaCl 128 mM, glucose 10 mM, NaH_2_PO_4_ · H_2_O 1.25 mM, NaHCO_3_ 25 mM, MgCl_2_ · 6H_2_O 2 mM, KCl 1 mM, mOsm 305 ±5) contained 2 mM of kynurenic acid and was perfused over slices at a rate of ∼ 2 mL/min.

To measure sIPSCs, fluorescent cells were patched with electrodes filled with an internal solution (KCl 135 mM, NaCl 12 mM, EGTA 0.5 mM, HEPES 10 mM, Mg-ATP 2.5 mM, Na-GTP 0.25 mM, pH 7.3, mOsm 280). Recordings were made in voltage-clamp mode, and cells were held at -60 mV. Recordings were analyzed using Clampfit (Molecular Devices). Using custom Python code, sIPSC amplitude was calculated by averaging all events in a 60-second window; frequency was calculated by summing the number of events and dividing it by 60 seconds. Access resistance was monitored throughout the experiment, and cells were excluded from the study if the access resistance changed by more than 30% from the start of the recording.

### Drugs

Fentanyl citrate (Cayman Chemical) was dissolved in molecular-grade water to a stock concentration of 20 mg/kg. Experimental concentrations of fentanyl were achieved by diluting the stock concentration to 0.2 mg/kg or 0.05 mg/kg with sterile, filtered saline. Working solutions were prepared the same day as the experiment, and fentanyl was administered I.P. [D-Ala2, N-Me-Phe4, Gly5-ol]-Enkephalin acetate salt (DAMGO) (Sigma) was dissolved in Milli-Q water to a stock concentration of 1 mM. The stock concentration was further diluted to 1 μM using aCSF the day of the experiment. Kynurenic acid (Sigma and Tocris Bioscience) was added to the aCSF the day of the experiment to a concentration of 2 mM.

### Experimental design and statistical analysis

For behavioral experiments, two-way ANOVAs were performed when comparing sex (male and female) and treatment (saline or fentanyl) for CPP score (% preference and time) comparisons. Repeated measures (RM) three-way ANOVAs were also used when comparing locomotion activity during conditioning days (day), treatment (saline and fentanyl) and sex (males and females). If missing values were present, due to exclusions from failed video acquisition, a mixed-effects three-way ANOVA was performed instead. All two-way ANOVAs were followed by a Tukey multiple comparison test or an uncorrected Fisher’s LSD post hoc analysis. When the data were normally distributed, a two-tailed paired *t*-tests was performed for comparing within-subject changes to CPP chamber preference and time spent in CS+ chamber during the pre- and post-test; however, if the data was not normally distributed, a two-tailed Wilcoxon test was performed instead.

For cFos experiments, two-way ANOVAs were performed when comparing sex (male and female) and treatment (saline or fentanyl) effects.

For electrophysiology experiments, RM two-way ANOVAs were performed when comparing within-sample changes in sIPSC amplitude or frequency pre- and post-DAMGO bath application across sexes.

Beyond exclusion of mice based on *a priori* criteria defined by pre-test performance, two additional mice were excluded from the analysis for conditioning days (missing values) due to camera malfunction precluding the analysis of these mice during the drug-paired (CS+) conditioning day (**Fig. 2C**). However, they continued throughout the rest of the CPP sessions and are represented in other statistical tests.

### Custom code availability

All custom scripts used for analysis can be found at the Juarez lab GitHub: thejuarezlab.

## Results

### Male and female mice acquire a preference for 0.2 mg/kg fentanyl in a conditioned place preference (CPP) paradigm

To test whether we can produce contextual associative learning to the rewarding properties of fentanyl in male and female mice, we used a CPP paradigm with 0.2 mg/kg fentanyl, as previously performed (**Fig. 1A**) (Montemarano et al., 2025, 2026b). A difference in locomotor activity was observed between males and females during conditioning sessions to a neutral stimulus (CS- sessions, **Fig. S1A,** repeated measures three-way ANOVA, sex effect: *F*_(1, 40)_= 13.24, *p*= 0.0007 and **Table S1**). As expected, fentanyl increased locomotor activity in both males and females across CS+ sessions (**Fig. 1B, C**, three-way ANOVA, interaction effect of day, sex and treatment: *F*_(1.524, 60.96)_= 3.464, *p*= 0.0497, for post hoc test of multiple comparisons, refer to **Table S1 and Table S2**; treatment effect: *F*_(1, 40)_= 55.08, *p*<0.0001).

**Figure 1.**
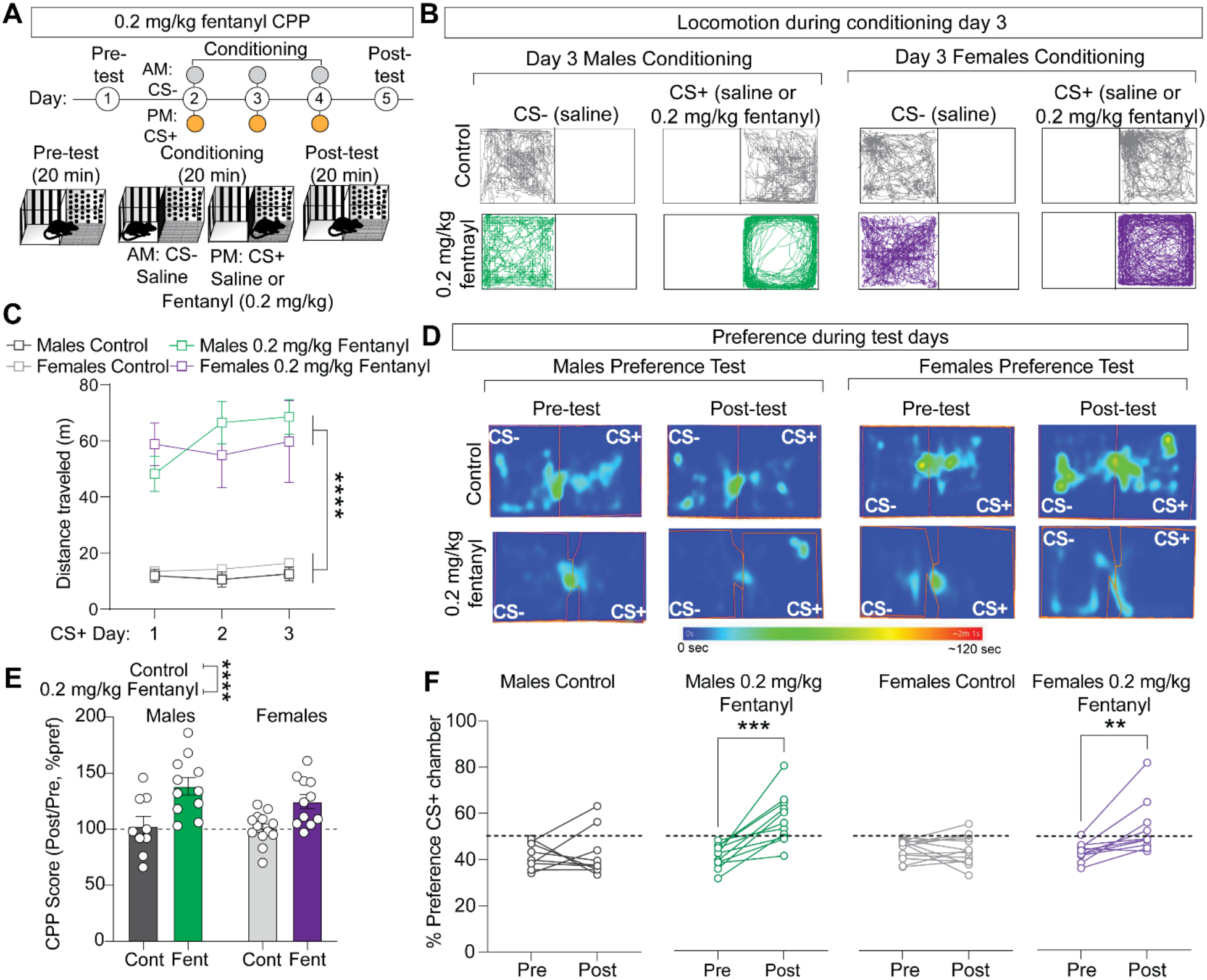
Fentanyl produces contextual association at a 0.2 mg/kg dose in males and females. ***A***, Fentanyl conditioned place preference (CPP) experimental timeline and schema for 0.2 mg/kg of fentanyl. Male and female mice underwent two preference tests (pre- and post-, 20 min each) separated by six conditioning sessions (2X/day, 3 days, 20 min each) for either saline (control, Cont) or fentanyl (0.2 mg/kg, Fent). ***B***, Representative locomotion track plots during day 3 of conditioning. ***C***, Locomotor activity during CS+ sessions following fentanyl (0.2 mg/kg) or saline injection. Fentanyl-paired male and female mice had higher locomotor activity than saline-paired mice. ***D***, Representative heat maps of pre- and post-test days; warmer colors indicate more time spent in an area of the CPP arena. ***E***, CPP score (% preference) of male and female mice conditioned with 0.2 mg/kg of fentanyl. Fentanyl male and female mice had higher preference for the fentanyl-paired chamber when compared with their saline counterparts. ***F***, Within-mouse paired comparisons of CS+ percentage preference during post- vs. pre-test. Fentanyl paired male and female mice showed increased preference for the CS+ arena on post-test when compared to pre-test. Values are expressed as mean ± SEM, *n*= 9-13/ group; main effect comparisons **p<0.01, ***p<0.001, \*\*\*\**p*<0.0001.

Next, we found that both male and female mice developed a preference for the 0.2 mg/kg fentanyl-paired chamber compared with saline-treated controls, as reflected by increased CPP scores, with no significant sex differences observed. (**Fig. 1D, E**, two-way ANOVA, treatment effect: *F*_(1, 40)_= 20.09; *p*< 0.001; **Fig. S1B** two-way ANOVA, treatment effect: *F*_(1, 40)_= 22.47; *p*< 0.0001, **Table S1**). The induction of fentanyl preference was also supported by the finding that within-subject preferences for the CS+ side of the chamber were higher in post-test compared to pre-test measurements in fentanyl-paired male and female mice (**Fig. 1F** and **Fig. S1C**; paired *t*-test, fentanyl males: *t*_(10)_= 5.216, *p*= 0.0004; Wilcoxon matched-pairs signed-rank tests, fentanyl females: *W*= 64.00, *p*= 0.0020).

### Male, but not female, mice acquire a preference for 0.05 mg/kg fentanyl in a CPP paradigm

To determine whether a lower dose of fentanyl supports contextual conditioning and the development of place preference in males and females, we performed CPP testing using 0.05 mg/kg fentanyl (**Fig. 2A**). Like the 0.2 mg/kg fentanyl dose, 0.05 mg/kg fentanyl induces a locomotor response in male and female mice during CS+ sessions when compared to saline controls, with no sex differences (**Fig. 2B, C**, three-way ANOVA, treatment effect: *F*_(1.00, 33.84)_= 52.27, *p*=<0.0001). We again observed differences in locomotor activity during the CS- sessions between males and females across conditioning days (**Fig. S2A**, three-way ANOVA, interaction effect of conditioning days and treatment: *F*_(1.815, 61.71)_= 7.341, *p*= 0.0019, for post hoc test of multiple comparisons refer to **Table S1** and **Table S2**; conditioning days effect: *F*_(1.815, 61.71)_= 24.56, *p*<0.0001; sex effect: *F*_(1, 34)_= 21.64, *p*<0.0001). Despite having similar locomotor responses to the 0.05 mg/kg fentanyl dose during conditioning days between males and females, we discovered that males, but not females, acquired a preference for the 0.05 mg/kg fentanyl-paired side of the CPP chamber, as measured by CPP score (**Fig. 2E**, two-way ANOVA, interaction effect: *F*_(1, 34)_= 5.233, *p*=0.0285; treatment effect: *F*_(1, 34)_= 18.61, *p*= 0.0001; sex effect: *F*_(1, 34)_= 5.996, *p*= 0.0196; Uncorrected Fisher’s LSD post hoc test; ^###^*p*= 0.0012, ^####^*p*<0.0001; **Fig. S2B**; two-way ANOVA, interaction effect: *F*_(1, 34)_= 5.235, *p*=0.0285; treatment effect: *F*_(1, 34)_= 18.46, *p*= 0.0001; sex effect: *F*_(1, 34)_= 6.068, *p*= 0.0190; Uncorrected Fisher’s LSD post hoc test; ^##^*p*= 0.0011, ^####^*p*<0.0001). Additionally, 0.05 mg/kg fentanyl paired male, but not female, mice developed an increase in percent preference and time spent on the CS+ paired side during post-test when compared to their pre-test (**Fig. 2F**, Wilcoxon matched-pairs signed-rank tests fentanyl males: *W*= 55.0, *p*=0.0020; **Fig. S2C**, Wilcoxon matched-pairs signed-rank tests fentanyl males: *W*= 55.0, *p*=0.0020; **Table S1**).

**Figure 2.**
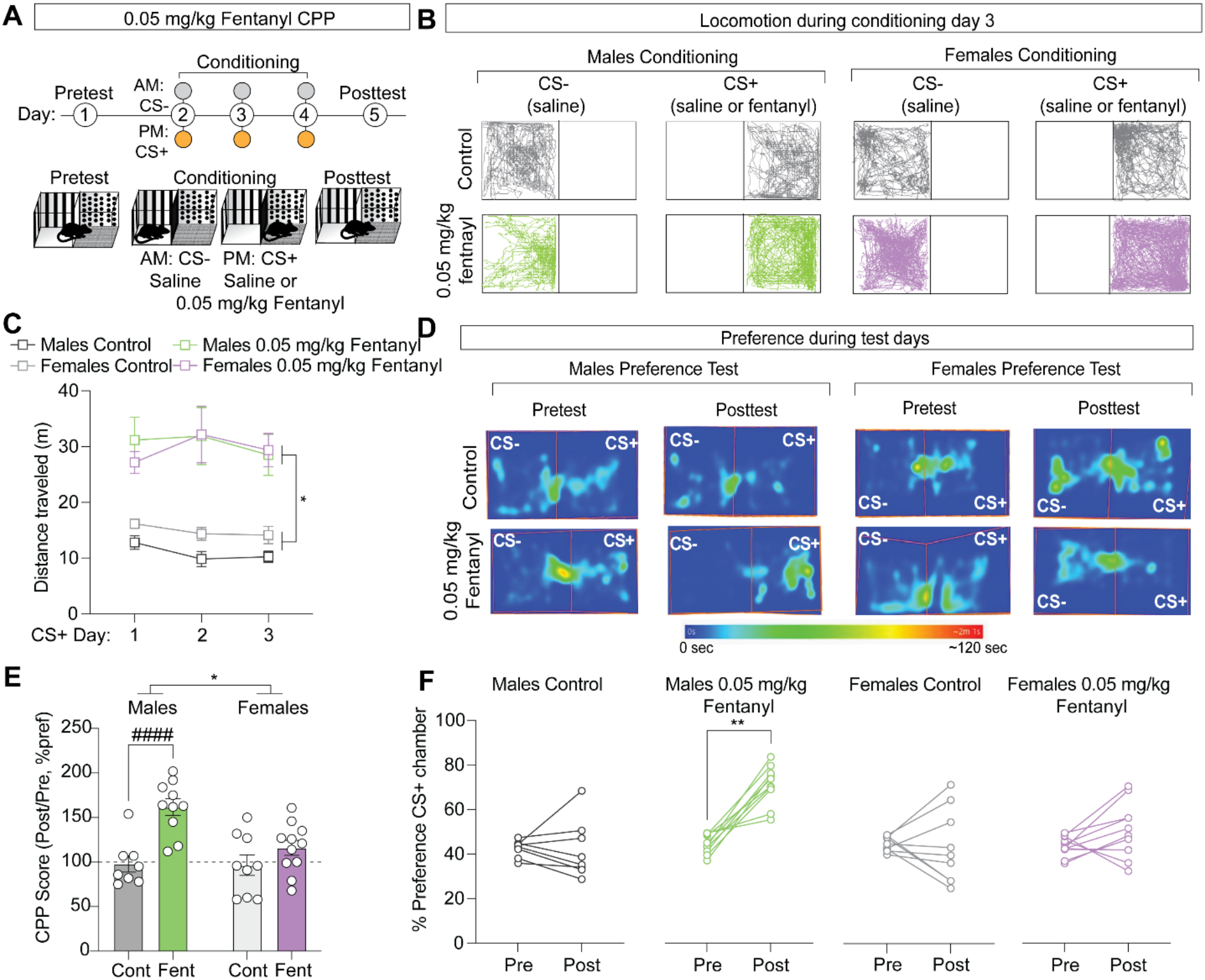
Fentanyl produces contextual association at 0.05 mg/kg of fentanyl in male, but not female mice. ***A***, Fentanyl CPP experimental approach schema for 0.05 mg/kg of fentanyl. ***B***, Representative track plots during day 3 of conditioning. ***C***, Locomotor activity during CS+ sessions following fentanyl (0.05 mg/kg) or saline injection. Fentanyl-paired male and female mice had higher locomotor activity than saline-paired mice. ***D***, Representative heat maps of pre- and post-test days; warmer colors indicate more time spent in a part of the CPP arena. ***E***, CPP score (% preference) of male an female mice conditioned with 0.05 mg/kg of fentanyl. Fentanyl-paired male mice had higher preference for the fentanyl-paired chamber when compared with female mice exposed to fentanyl and their sex-matched saline counterparts. **F**, Within-mouse paired comparisons of CS+ percentage preference during post- vs. pre-test. Fentanyl paired male mice showed increased preference for the CS+ arena on post-test when compared to pre-test. Values are expressed as mean ± SEM, *n*= 8-11/ group; main effect, \**p*<0.05, \*\**p*<0.001; post hoc test, ^####^*p*<0.0001.

### 0.2 mg/kg fentanyl preferentially activates *Cck*_VTA_, but not *Crhr1*_VTA_, dopamine neurons in male and female mice

Increased VTA dopamine subpopulation activity and dopamine signaling in the NAc have been described to be influential in the development of drug-paired associative learning (Corre et al., 2018; Covey and Cheer, 2019; Montemarano et al., 2026a). Past studies have established differential activation profiles after opioid exposure, depending on their projection targets within the NAc (Corre et al., 2018; Montemarano et al., 2026b; Simmons et al., 2019). Recently, it was shown that male rodents under inflammatory pain have increased fentanyl-evoked VTA dopamine neuron activity (Higginbotham et al., 2025). Yet, whether there are also sex-specific effects on opioid activation of VTA dopamine subpopulations that project to subregions of the NAc, and whether activation is the same across different doses, has yet to be explored. Using a Cre-recombinase-inducible, synapse-specific marker virus with *Crhr1*-Cre or *Cck*-cre mice (**Fig. 3A**), we confirmed that *Crhr1*_VTA_ subpopulations project primarily to the NAc core and *Cck*_VTA_ subpopulations project primarily to the NAc mShell (**Fig. 3B**). This allows us to isolate distinct NAc-projecting VTA subpopulations for further study.

**Figure 3.**
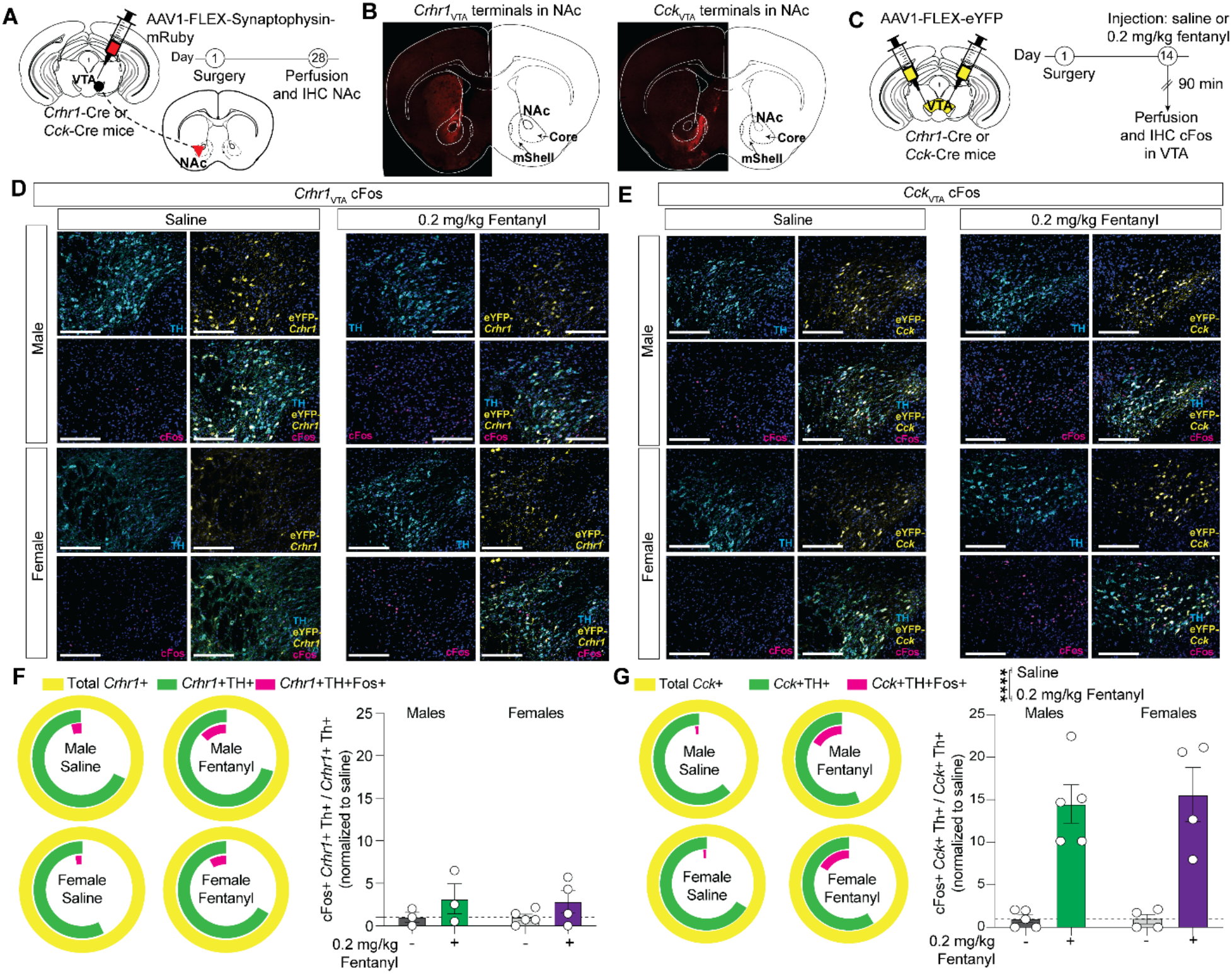
*Cck*_VTA_ dopamine subpopulations are preferentially activated after a single 0.2 mg/kg fentanyl injection. ***A***, Viral strategy to express a synapse-specific fluorophore in a cell type specific manner to visualize VTA terminals in the NAc. *Crhr1* or *Cck-*Cre mice were injected with AAV1-FLEX-synaptophysin-mRuby in the VTA. ***B***, Representative images of NAc sections with *Crhr1*_VTA_ terminals (red) in the NAc core (left) and *Cck*_VTA_ terminals (red) in the NAc mshell (right). ***C***, Experimental timeline of AAV1-FLEX-eYFP injection into the VTA of *Crhr1* or *Cck-*Cre mice for immunohistochemistry quantification of cFos in tyrosine hydroxylase (TH)+ eYFP-labeled VTA dopamine cell bodies. ***D-E***, Representative images of immunohistostaining of identified VTA dopamine neurons. Blue is DAPI, yellow is *Crhr1* (***D***) or *Cck* (***E***) identified neurons with viral eYFP, magenta is cFos, and cyan is dopamine (TH+) of male (top) and female (bottom) mice after saline (left) or 0.2 mg/kg fentanyl exposure. ***F***, Proportion of *Crhr1* neurons (left) co-expressing TH (*Crhr1*_VTA_:TH+) in green and cFos in magenta. Quantification of *Crhr1*-expressing neurons of the VTA activated by a single injection of 0.2 mg/kg of fentanyl, normalized to saline (right) showing no differences based on treatment or sex. **G**, Proportion of *Cck* neurons (left) co-expressing TH (green) (*Cck*_VTA_:TH+) and cFos (magenta). Quantification of *Cck*-expressing neurons of the VTA activated by a single injection of 0.2 mg/kg of fentanyl, normalized to saline (right). Values are expressed as mean ± SEM, *n*= 3-5/group. Scale bar 50 µm; main effect \*\*\*\**p*<0.0001. Total *Crhr1*_VTA_ -expressing cells 148-258 cells/group; total *Cck*_VTA_-expressing cells 441-588 cells/group.

We sought to profile the induction of VTA dopamine subpopulations after a single opioid exposure between males and females by co-labeling these genetically identified subpopulations with tyrosine hydroxylase (TH, the rate-limiting enzyme for dopamine production) and cFos, an immediate early gene and marker of increased neural activity. To induce the activation of these VTA dopamine neurons, we injected a single dose of saline or 0.2 mg/kg of fentanyl. We injected either *Crhr1*-Cre or *Cck*-Cre male and female mice with AAV1-FLEX-eYFP and performed immunohistochemistry to quantify cFos induction in these genetically identified VTA dopamine neuron subpopulations (**Fig. 3C**). We quantified co-expression of cFos in eYFP-labeled cells that also have TH (*Crhr1*_VTA_:TH+ or *Cck*_VTA_:TH+) after a single injection of 0.2 mg/kg fentanyl, a dose at which both males and females demonstrated CPP (**Fig. 1E**, and **Fig. S1B, C**). Overall, we found that in VTA TH+ populations, fentanyl induces higher cFos expression than saline in male and female mice (**Fig. 3D, E** and **Fig. S3A-C;** two-way ANOVA, interaction effect: *F*_(1, 29)_= 5.014, *p*= 0.033; treatment effect: *F*_(1, 29)_= 83.73, *p*<0.0001; sex effect: *F*_(1, 29)_= 6.323, *p*= 0.0177; Uncorrected Fisher’s LSD post hoc test, ^##^p<0.001, ^####^p<0.0001; **Table S1**). Yet, when analyzing cFos induction at a subpopulation level (**Fig. 3D-G** and **Fig. S3D-E**), we found that this 0.2 mg/kg fentanyl cFos induction in male and female mice did not increase cFos expression in the *Crhr1*_VTA_:TH+ (VTA→NAc core projecting) population (**Fig. 3F**, and **Fig. S3D** and **Table S1**). However, we found that this 0.2 mg/kg fentanyl dose specifically produced cFos induction on male and female mice in the *Cck*_VTA_:TH+ (VTA→NAc mShell projecting) neurons (**Fig. 3G**; two-way ANOVA, treatment effect: *F*_(1, 14)_= 52.94; *p*<0.0001; **Fig. S3E;** two-way ANOVA, treatment effect: *F*_(1, 14)_= 53.04; *p*<0.0001).

### Male, but not female, *Cck*_VTA_ dopamine neurons are activated by 0.05 mg/kg fentanyl

Our earlier results showed that males, but not females, were able to acquire a preference for fentanyl-paired contexts at a lower dose of fentanyl (0.05 mg/kg, **Fig. 2E** and **Fig. S2B, C**). Thus, we wanted to determine if there was a sex-specific sensitivity to VTA dopamine neuron activation at this dose. Interestingly, we found that male, but not female, VTA TH+ neurons are activated by 0.05 mg/kg fentanyl, consistent with our low-dose fentanyl CPP data (**Fig. S4C**, two-way ANOVA, interaction effect: F(_1, 27_)= 5.589, p= 0.0255; treatment effect: *F*_(1, 27)_= 22.34, *p*<0.0001; Uncorrected Fisher’s LSD post hoc test, ^#^*p*= 0.0103, ^####^*p*<0.0001). When performing a subpopulation analysis, we found no drug-induced differences in *Crhr1*_VTA_:TH+ neurons following 0.05 mg/kg fentanyl exposure (**Fig. 4A, B**, **Fig. S4D,** and **Table S1**). Yet, after 0.05 mg/kg fentanyl exposure, *Cck*_VTA_:TH+ neurons in male, but not female, mice had increased cFos activation (**Fig. 4C, D**, two-way ANOVA, interaction effect: *F*_(1, 12)_= 5.278 *p*= 0.0404; treatment effect: *F*_(1, 12)_= 23.96, *p*= 0.0004; sex effect: *F*_(1, 12)_= 5.278, *p*= 0.0404; Uncorrected Fisher’s LSD post hoc test, ^##^p<0.01, ^###^*p*<0.0001; **Fig. S4E**, two-way ANOVA, interaction effect: *F*_(1, 12)_= 4.855 *p*= 0.0478; treatment effects: *F*_(1, 12)_= 24.12, *p*= 0.0004; Uncorrected Fisher’s LSD post hoc test; ^##^*p*= 0.01, ^###^*p*<0.001).

**Figure 4.**
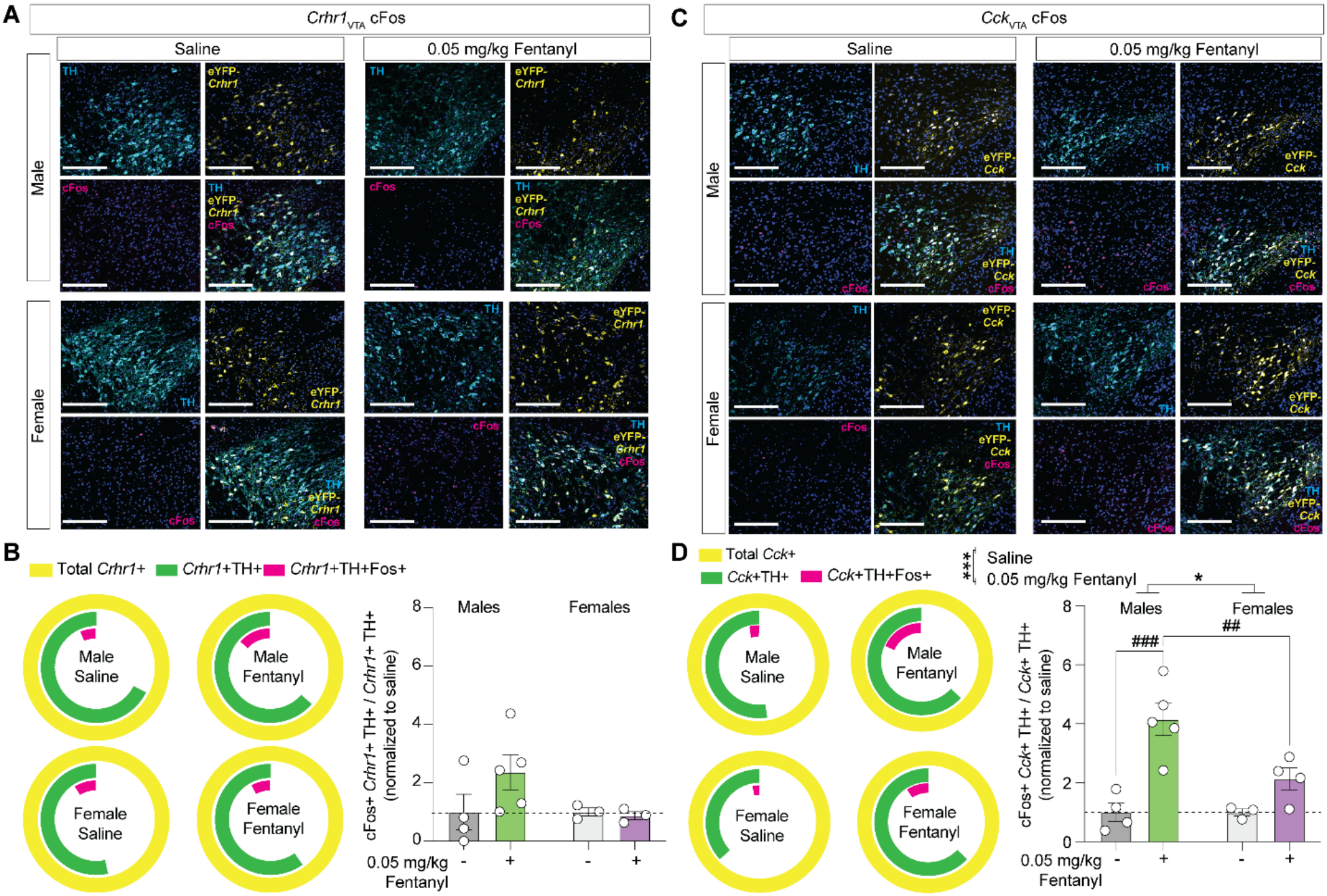
Male, but not female, *Cck*_VTA_ dopamine subpopulations are activated after a single exposure to 0.05 mg/kg. ***A***, Representative images of immunohistostaining of identified *Crhr1*_VTA_:TH+ neurons. Blue is DAPI, yellow is *Crhr1*_VTA_ identified neurons with eYFP, magenta is cFos, and cyan is dopamine of male (top) and female (bottom) mice after saline (left) or 0.05 mg/kg fentanyl exposure. ***B***, Proportion of *Crhr1*_VTA_ neurons (left) co-expressing TH (dopamine marker) in green and cFos in magenta. Quantification of *Crhr1*-expressing neurons of the VTA activated by a single injection of 0.05 mg/kg of fentanyl, normalized to saline (right). ***C***, Representative images of immunohistostaining of identified *Cck*_VTA_:TH+ neurons. Blue is DAPI, yellow is *Cck* _VTA_ identified neurons with eYFP, magenta is cFos, and cyan is dopamine of male (top) and female (bottom) mice after saline (left) or 0.05 mg/kg fentanyl exposure. ***D***, Proportion of *Cck* _VTA_ neurons (left) co-expressing TH (green) and cFos (magenta). Quantification of *Cck*-expressing neurons of the VTA activated by a single injection of 0.05 mg/kg of fentanyl, normalized to saline (right). Values are expressed as mean ± SEM, *n*= 6-10/group (***C***); *n*= 3-5/group; Main effect, \**p*<0.05 (***D***); post hoc comparisons, ^##^p<0.01, ^###^p<0.001. Total *Crhr1*_VTA_ -expressing cells 189-312 cells/group; total *Cck*_VTA_ -expressing cells 452-888 cells/group. Scale bar 50 µm.

### Mu-opioid receptor activation with DAMGO reduced inhibitory connectivity and signaling in a cell type-specific manner in male and female mice

Differential cFos induction observed in the VTA dopamine neuron subpopulations suggests that the canonical disinhibition hypothesis may not be uniform across VTA dopamine neuron subpopulations. To determine if the difference in cFos activation after fentanyl exposure in *Cck*_VTA_ and *Crhr1*_VTA_ dopamine neurons is due to differences in mu-opioid receptor-sensitive inhibitory inputs onto these subpopulations, we performed whole-cell patch-clamp recordings and measured sIPSCs before and after bath application of the MOR agonist DAMGO. *Cck*-cre and *Crhr1*-cre mice were injected with AAV1-EF1a-FLEX-eYFP in the VTA to allow for fluorescent visualization of subpopulations for voltage-clamp recordings (**Fig. 5A**). DAMGO bath application resulted in decreased frequency and unaltered amplitude in *Crhr1*_VTA_ neurons from male and female mice (**Fig. 5B-D**, sIPSC frequency: RM two-way ANOVA, treatment effect *F*_(1, 22)_= 20.12, *p*= 0.0002 and subject effect *F*_(22, 22)_= 8.750, *p*<0.0001, and **Table S1**). Interestingly, we observed that DAMGO bath application not only decreased sIPSC frequency in *Cck*_VTA_ neurons from male and female mice (**Fig. 5B, E**, Frequency: RM two-way ANOVA, treatment effect *F*_(1, 25)_= 41.26, *p*<0.0001 and subject effect *F*_(25, 25)_= 10.83, *p*<0.0001), but also caused a decrease in sIPSC amplitude in this subpopulation in both sexes (**Fig. 5B, F**; Amplitude: repeated measures two-way ANOVA, treatment effect *F*_(1, 25)_= 19.82, *p*= 0.0002 and subject effect *F*_(25, 25)_= 6.315, *p*<0.0001).

**Figure 5.**
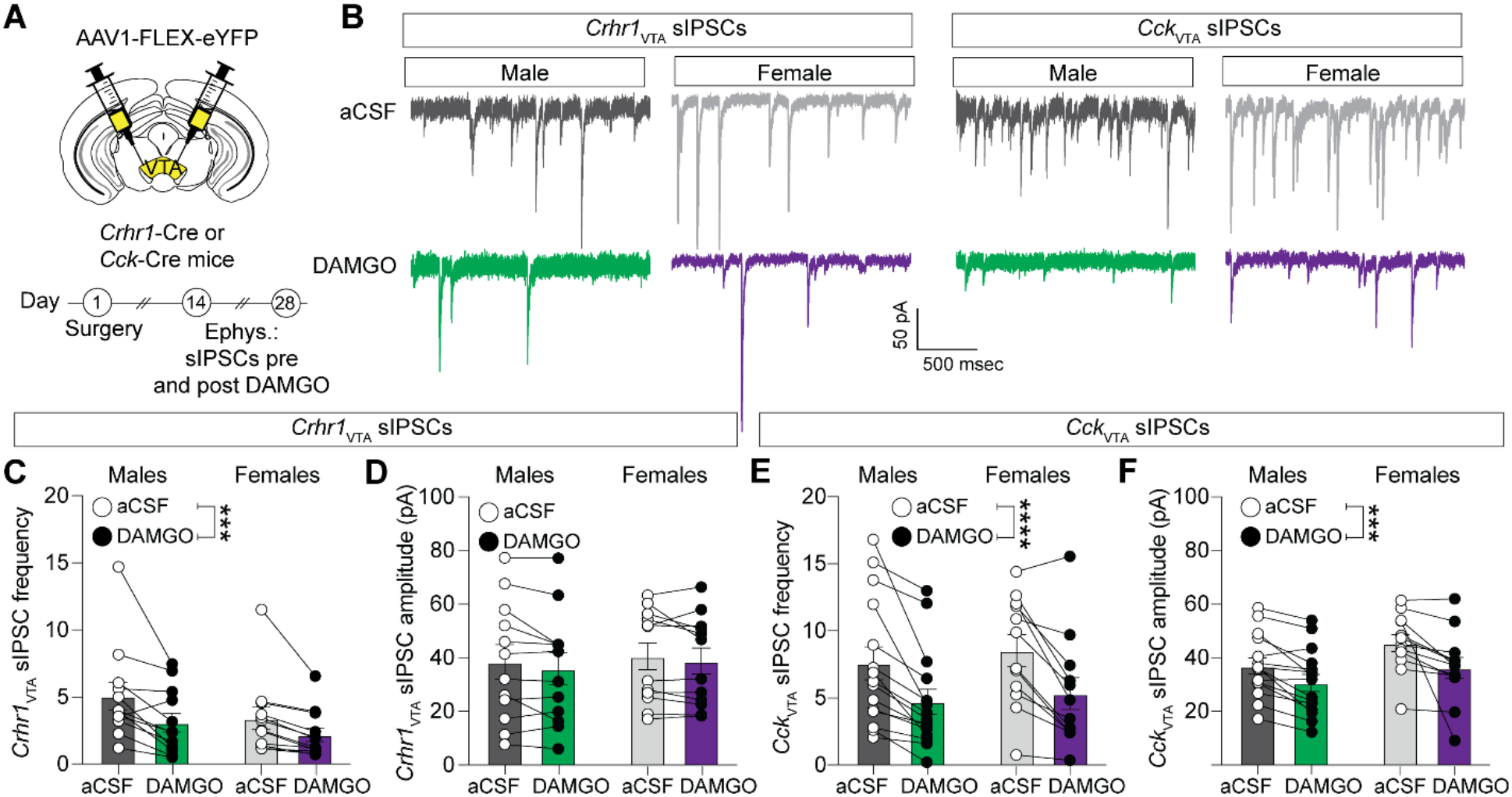
DAMGO-mediated inhibition of spontaneous inhibitory synaptic currents (sIPSCs) is specific to the *Cck*_VTA_ subpopulation. ***A***, Viral strategy and experimental timeline to perform whole-cell patch-clamp electrophysiology of sIPSCs on *Crhr1*_VTA_ or *Cck*_VTA_ eYFP-identified neurons. *Crhr1*-Cre or *Cck*-Cre male and female mice are injected with AAV-FLEX-eYFP into the VTA. ***B***, Representative sIPSC traces of *Crhr1*_VTA_ (left) and *Cck*_VTA_ (right) neurons of male and female mice before (top) and after (bottom) bath application of mu-opioid receptor agonist, DAMGO. ***C-D***, *Crhr1*_VTA_ sIPSCs frequency (***C***) and amplitude (***D***) before and after DAMGO bath application. *Crhr1*_VTA_ neurons show a decrease in frequency of sIPSCs events in both males and females and unaltered sIPSC amplitude in both sexes. ***E-F***, *Cck*_VTA_ sIPSCs recordings of frequency (***E***) and amplitude (***F***) before and after DAMGO bath application. *Cck*_VTA_ neurons show a decrease in frequency and amplitude of events in both males and females. Values are expressed as mean ± SEM, *n*=12-15 cells/group; main effect \*\*\**p*<0.001, \*\*\*\**p<*0.0001.

## Discussion

Here, we aimed to investigate sex differences in opioid reward learning, the recruitment of dopamine VTA subpopulations after fentanyl exposure, and the inhibitory electrophysiological properties of these subpopulations in response to MOR activation. To achieve this, we used an array of techniques such as fentanyl CPP, immunohistochemistry, and whole-cell patch clamp electrophysiology. We were able to identify differential behavioral and molecular responses in male and female mice when exposed to different fentanyl doses. The fentanyl dose of 0.2 mg/kg was able to induce CPP and produce increased cFos, an immediate early gene and a marker of increased neural activity, after a single exposure in male and female mice. We discovered this induction of cFos was specific to the *Cck*_VTA_ dopamine subpopulation that projects to the NAc medial shell. Alternatively, the lower fentanyl dose of 0.05 mg/kg of fentanyl produced CPP and increased cFos in male mice, while females did not develop a CPP or have an induction in cFos activation. Again, *Crhr1*_VTA_ dopamine neuron activity did not show increased activation when compared to control in both males and females, yet *Cck*_VTA_ dopamine neurons showed increased activation in only males and not females. Finally, when looking at the effects on inhibitory tone after MOR activation, we found that the *Crhr1*_VTA_ subpopulation had decreased sIPSC frequency, but no change in amplitude after DAMGO bath application. On the other hand, *Cck*_VTA_ neurons showed a decrease in both sIPSC frequency and amplitude of events after DAMGO bath application. Taken together, these findings suggest a sensitivity to dose and sex in opioid reward learning and identify distinct activation patterns of VTA dopamine neurons in response to fentanyl. Moreover, our findings also suggest that MOR-mediated regulation is not uniform across VTA dopamine subpopulations.

### Males and females have differential fentanyl CPP associative learning

Recent studies have looked at sex as a biological variable when studying the rewarding properties of opioids (Collins et al., 2016; Downs et al., 2024; Little and Kosten, 2023). Some demonstrated that there are differential sensitivities to opioids between males and females (Collins et al., 2016; Gaulden et al., 2021), with the results of these studies varying by animal model (mice/rats) and type of opioid used (Little and Kosten, 2023). In line with other research group findings (Boorman et al., 2025; Collins et al., 2016; Gaulden et al., 2021; Mickley et al., 1990; Schlussman et al., 2008; Smith et al., 2009), during the drug-paired conditioning session, we found that both males and females showed increased locomotor activity when exposed to fentanyl compared to their saline counterparts. This locomotor difference was even observed for females at the lower fentanyl dose (0.05 mg/kg), a dose that we discovered does not promote the formation of fentanyl CPP in females. On the other hand, during saline-paired conditioning sessions, female mice also showed higher locomotor activity than male mice, especially females belonging to the fentanyl group at both doses. Intriguingly, this might be an inherent trait of female mice behavior, even in baseline states as reported before (Bernstein et al., 2024; Borbélyová et al., 2019). Our results further indicate that males are more sensitive to fentanyl by the development of fentanyl CPP with both 0.2 and 0.05 mg/kg doses. With females only developing a preference for the higher fentanyl concentration (0.2 mg/kg), this suggests that males are more susceptible to the rewarding properties of fentanyl and its ability to form memories of contextual associations.

### VTA dopamine subpopulations show a differential activation pattern after fentanyl exposure

In the past, dopamine neurons of the VTA were thought to act as a uniform unit in their cellular and behavioral functions. However, accumulating evidence has demonstrated that VTA dopamine neurons are molecularly and functionally diverse in response to opioids (Cooper et al., 2017; Doyle and Mazei-Robison, 2021; Juarez and Han, 2016; Lammel et al., 2011; Morales and Margolis, 2017; Poulin et al., 2018). Furthermore, it is believed that the heterogeneity of VTA dopamine neurons stems from several sources including their molecular and cellular profiles, their projection targets, and the inputs they receive. Among the regions VTA dopamine neurons innervate, the NAc is of interest due to its involvement in reward processing and its dysregulation in substance use disorders (Ambroggi et al., 2011; Cooper et al., 2017; Fields, 2007; Yang et al., 2018). The NAc itself can be subdivided into the NAc core and shell (medial and lateral) (Castro and Bruchas, 2019; Elum et al., 2024; Floresco, 2015; Heymann et al., 2020; Záborszky et al., 1985) with these subdivisions having different roles across the opioid use experience (Dalton et al., 2014; Di Chiara, 2002; Di Chiara et al., 2004; Lecca et al., 2007; Pontieri et al., 1995; Simmons et al., 2019). Subsequent studies have demonstrated that within the NAc shell, the VTA projections going to the mShell are preferentially activated after rewarding stimuli such as opioids and stimulants (Corre et al., 2018; Lammel et al., 2014, 2011), making this NAc subregion of interest to our study. Our findings demonstrate that after a single 0.2 mg/kg fentanyl injection, VTA dopamine neurons are activated in a projection-specific manner. This subpopulation-specific activation is like other findings (Corre et al., 2018; Morison et al., 2025). Our findings here expand on these past findings to identify that the *Cck*_VTA_ subpopulation projecting to the NAc mShell is preferentially activated after a single fentanyl injection and that these responses may vary depending on dose and sex.

### *Crhr1*_VTA_ and *Cck*_VTA_ subpopulations are differentially affected by MOR activation

The classical framework of opioids effects on dopamine neurons of the VTA is known as dopamine disinhibition and has been extensively described (S. Johnson and North, 1992; S. W. Johnson and North, 1992). However, this framework does not consider the heterogeneity of dopamine neurons of the VTA (Fields and Margolis, 2015; Juarez and Han, 2016; Morales and Margolis, 2017). Utilizing this heterogeneous characteristic of the VTA, previous findings have reported that, at baseline states, *Crhr1*_VTA_ and *Cck*_VTA_ neurons have different inhibitory synaptic properties. With *Crhr1*_VTA_ neurons demonstrating smaller baseline sIPSC amplitude than *Cck*_VTA_ neurons, however, both VTA subpopulations have similar sIPSC frequency of events at baseline (Elum et al., 2024). Consistent with these results, our findings indicate that in the presence of a MOR agonist (DAMGO), these subpopulations vary in their inhibitory responses in sIPSC frequency and amplitude. We showed that after DAMGO bath application the *Crhr1*_VTA_ population had decreased sIPSC frequency of events and unaltered amplitude in both males and females. In contrast, DAMGO bath application reduced the frequency and amplitude of sIPSC events in the *Cck*_VTA_ population in both males and females. The effects of MOR-activation on sIPSC amplitude in this subpopulation is especially intriguing, and we hope to determine these mechanisms in the future. These data suggest that inhibitory inputs to these VTA subpopulations might not follow the classical dopamine disinhibition framework. Furthermore, other studies have described GABAergic transmission on VTA to be diverse and dependent on projection targets to modulate VTA dopamine neuron activity (Heymann et al., 2020; Matsui et al., 2014; Matsui and Williams, 2011). While our recordings do not allow us to distinguish between specific GABAergic inhibitory inputs, future studies will aim to determine their individual contributions to our demonstrated MOR-mediated modulation of *Crhr1*_VTA_ and *Cck*_VTA_ dopamine neurons and whether there is differential connectivity based on sex.

## Authors contributions

- KFF: performed research, analyzed data, Wrote the first draft of the paper, Wrote the paper
- BAO: performed research, analyzed data
- NS: analyzed data
- CN: performed research, analyzed data
- SF: performed research, analyzed data
- IAW: performed research
- BJ: Designed research, analyzed data, Edited the paper

## Acknowledgments

This work was supported by the National Institute of Drug Abuse Grant: NIDA DA054265 and NIDA DA054265-04S1. Additional funding was provided by the National Institute of General Medical Sciences Grant: GM144951-03.

