## Supplemental Materials for "Sex Differences in Fentanyl Reward Learning and Recruitment of Ventral Tegmental Area Dopamine Neuron Subpopulations"

### SUPPLEMENTARY MATERIALS

#### Supplemental Figures:

**Figure S1**

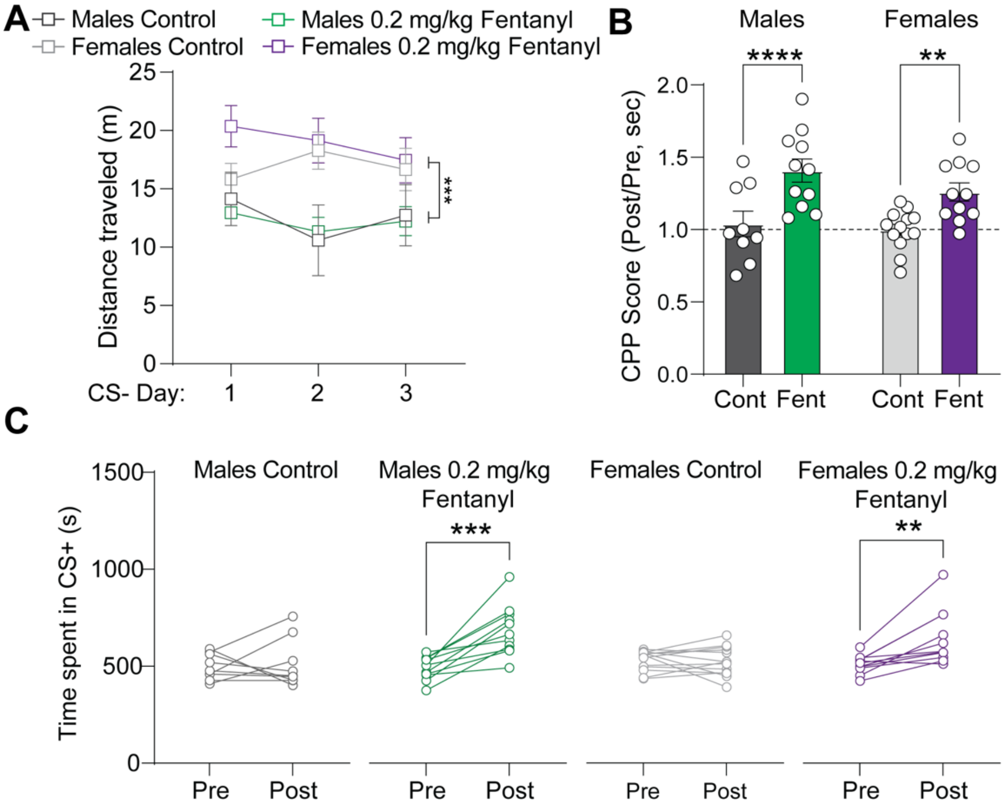

**Figure S1**

***A***, Locomotor activity during CS- sessions following saline injections. Female mice had higher locomotor activity when compared to male mice. ***B***, CPP score (time, sec) of mice conditioned with 0.2 mg/kg of fentanyl. Fentanyl-paired male and female mice had higher CPP scores for the fentanyl paired chamber compared with their saline counterparts. **C**, Within-mouse paired comparison of time in the CS- chamber during pre- vs. post-test. Fentanyl paired male and female mice showed increased time spent on the CS+ arena during post-test when compared to their pre-test times. Values are expressed as mean $\pm$ SEM, $n$= 9-13/ group; main effect comparisons, **$p<0.01$, ***$p<0.001$, ****$p<0.0001$.

### Figure S2

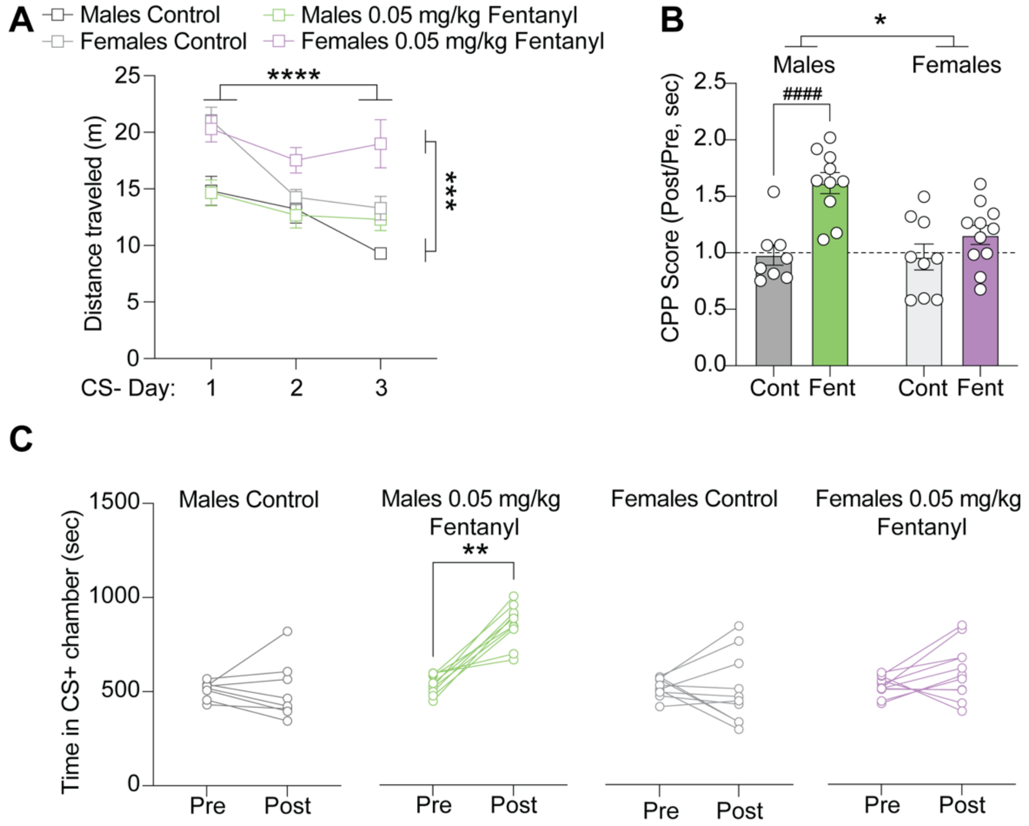

**Figure S2**

***A***, Locomotor activity during CS- sessions following saline injections of the 0.05 mg/kg CPP session. Female mice from the fentanyl exposed group had higher locomotor activity across conditioning days when compared to male mice. Saline-treated females had higher locomotor activity on conditioning day one when compared to saline male mice. ***B***, CPP score (time, sec) of mice conditioned with 0.05 mg/kg of fentanyl. Fentanyl-paired male mice had higher preference for the fentanyl paired chamber compared with female mice and their saline counterparts. **C**, Within-mouse paired comparisons of time spend in the CS+ chamber during preference tests. Fentanyl paired male mice showed increased time spent in the CS+ arena on post-test when compared to pre-test. Values are expressed as mean $\pm$ SEM, $n$= 8-11/ group; main effect, *$p<0.05$, **$p<0.01$, ***$p<0.001$, ****$p<0.0001$; post hoc comparisons, $^{\#\#\#\#}p<0.0001$.

### Figure S3

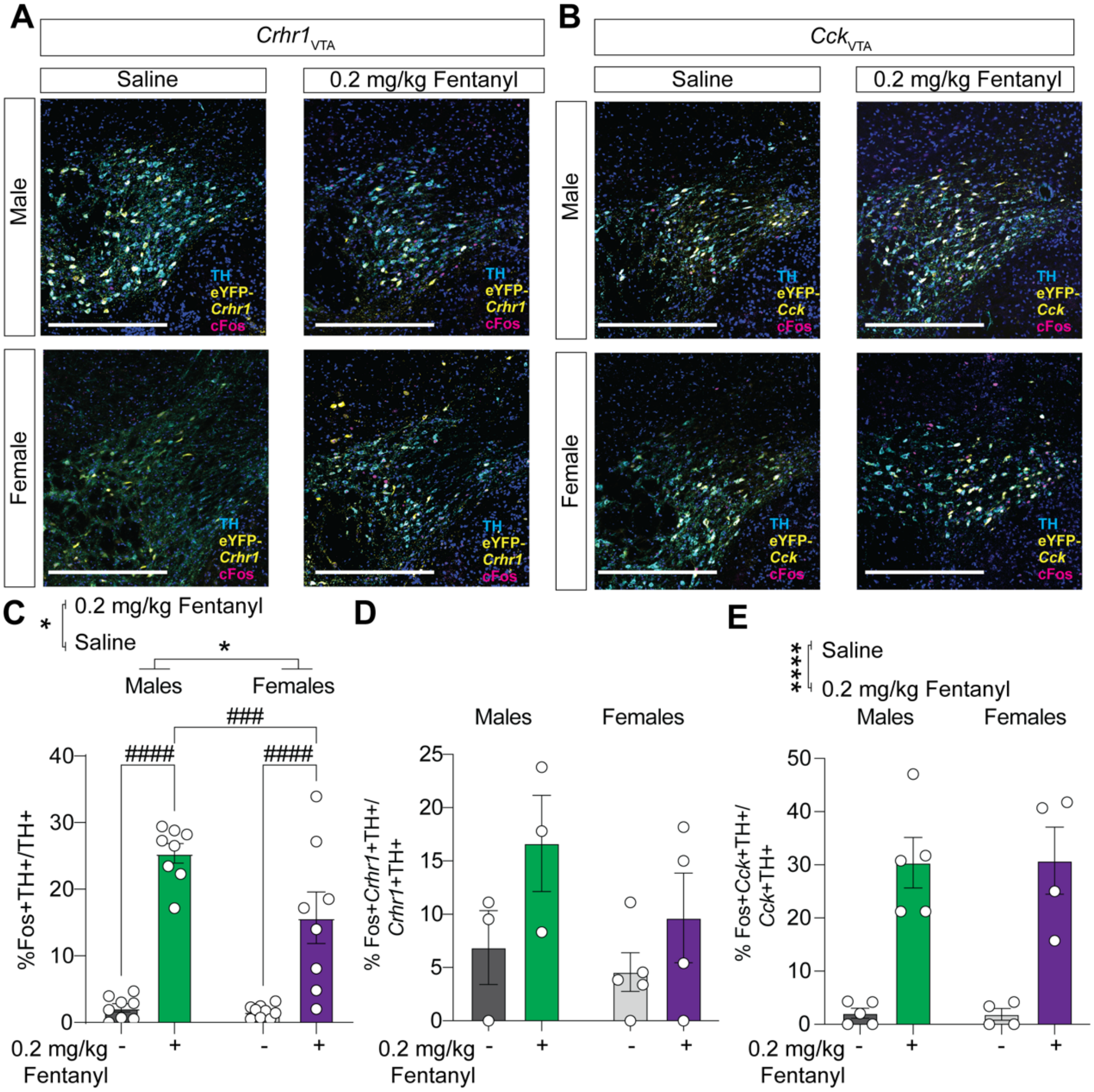

**Figure S3**

***A-B***, Zoomed-out representative images of immunohistostaining of identified VTA dopamine subpopulations. Blue is DAPI, yellow is *Crhr1* (***A***) or *Cck* (***B***) identified neurons with eYFP, magenta is cFos, and cyan is dopamine of male (top) and female (bottom) mice. ***C***, Quantification of cFos in total $TH_{VTA}$ dopamine neurons (from *Crhr1* and *Cck* experiments) activation after a single dose of 0.2 mg/kg of fentanyl. ***D***, Quantification of the percentage of $Crhr1_{VTA}$-expressing neurons activated by a single injection of 0.2 mg/kg of fentanyl. ***E***, Quantification of the percentage of $Cck_{VTA}$-expressing neurons activated by a single injection of

0.2 mg/kg of fentanyl. Values are expressed as mean $\pm$ SEM, $n$= 8-9/group (panel **C**); $n$= 3-5/group (***D***); $n$= 4-5/group (***E***) main effect, $*p<0.05$, $****p<0.0001$; post hoc comparisons, $^{\#\#\#}p<0.001$, $^{\#\#\#\#}p<0.0001$. Scale bar 100 µm.

### Figure S4

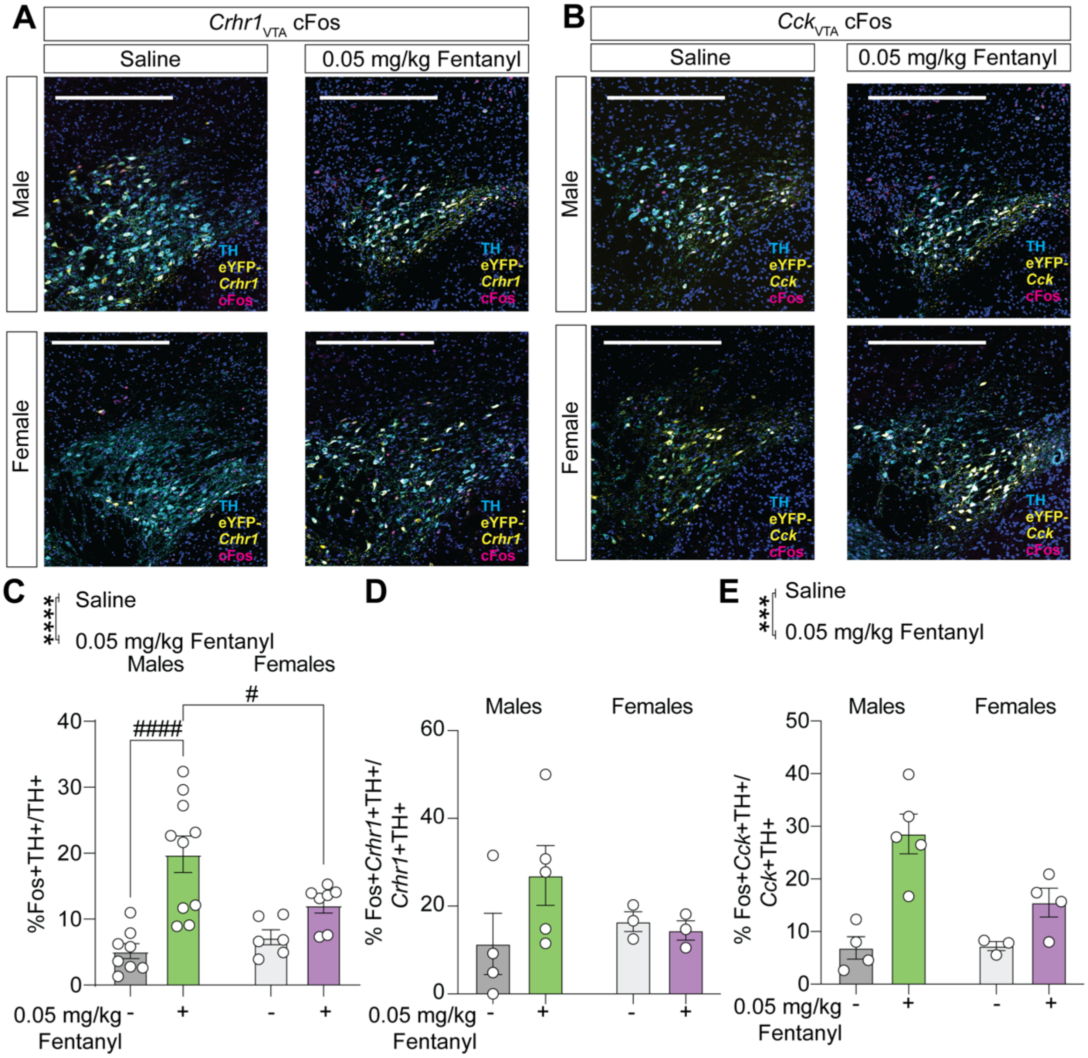

**Figure S4**

***A-B***, Zoomed-out representative images of immunohistostaining of identified VTA dopamine subpopulations. Blue is DAPI, yellow is *Crhr1* (***A***) or *Cck* (***B***) identified neurons with eYFP, magenta is cFos, and cyan is dopamine of male (top) and female (bottom) mice. ***C***, Quantification of cFos in total $TH_{VTA}$ dopamine neurons (from $Crhr1_{VTA}$ and $Cck_{VTA}$ experiments) activation after a single dose of 0.05 mg/kg of fentanyl. ***D***, Quantification of the percentage of $Crhr1_{VTA}$-expressing neurons activated by a single injection of 0.05 mg/kg of fentanyl. ***E***, Quantification of the percentage of $Cck_{VTA}$-expressing neurons activated by a single injection of

0.05 mg/kg of fentanyl. Values are expressed as mean ± SEM, $n$= 6-10/group (panel **C**); $n$= 3-5/group (***D***); $n$= 3-5/group (***E***) main effect, $***p<0.001$, $****p<0.0001$; post hoc comparisons, $^{\#\#}p<0.05$, $^{\#\#\#\#}p<0.0001$. Scale bar 100 µm.

### Supplementary Tables:

#### Table S1: Statistics for Main Figures

| Figure | Test | Effects | F-Statistics/T-statistics | P value | Post hoc |
|---|---|---|---|---|---|
| **Figure 1** | | | | | |
| Figure 1C | Three-way ANOVA | Conditioning Day | $F (1.524, 60.96) = 3.019$ | 0.0695 | Refer to Table S2 for specific comparisons. |
| | | Sex | $F (1, 40) = 0.0003800$ | 0.9845 | |
| | | Treatment | $F (1, 40) = 55.08$ | <0.0001 | |
| | | Conditioning day x Sex | $F (1.524, 60.96) = 2.290$ | 0.1224 | |
| | | Conditioning Day x Treatment | $F (1.524, 60.96) = 1.764$ | 0.1866 | |
| | | Sex x Treatment | $F (1, 40) = 0.2554$ | 0.6161 | |
| | | Conditioning Day x Sex x Treatment | $F (1.524, 60.96) = 3.464$ | 0.0497 | |
| Figure 1E | Two-way ANOVA | Interaction | $F (1, 40) = 0.8128$ | 0.3727 | n/a |
| | | Treatment | $F (1, 40) = 20.09$ | <0.0001 | |
| | | Sex | $F (1, 40) = 1.368$ | 0.249 | |
| Figure 1F | Wilcoxon test | Males Saline Post vs. Pre | -1 | >0.9999 | n/a |
| | | Females Saline Post vs. Pre | 7 | 0.8394 | |
| | | Females Fentanyl Post vs. Pre | 64 | 0.002 | |
| | Paired t-test | Males Fentanyl Post vs. Pre | $t=5.216, df=10$ | 0.0004 | |
| **Figure 2** | | | | | |
| Figure 2C | Three-way ANOVA | Conditioning Day | $F (2.000, 65.70) = 0.4215$ | 0.6579 | n/a |
| | | Sex | $F (1.000, 33.84) = 0.3671$ | 0.5486 | |
| | | Treatment | $F (1.000, 33.84) = 52.27$ | <0.0001 | |
| | | Conditioning day x Sex | $F (2.000, 65.70) = 0.3774$ | 0.6871 | |

| | | | | | |
|---|---|---|---|---|---|
| | | Conditioning Day x Treatment | $F (2.000, 65.70) = 1.101$ | 0.3386 | |
| | | Sex x Treatment | $F (1.000, 33.84) = 1.128$ | 0.2956 | |
| | | Conditioning Day x Sex x Treatment | $F (2.000, 65.70) = 0.2048$ | 0.8153 | |
| Figure 2E | Two-way ANOVA | | | | Uncorrected Fisher's LSD post hoc |
| | | Interaction | $F (1, 34) = 5.233$ | 0.0285 | Saline: Males vs. Females $p=0.9143$ |
| | | Sex | $F (1, 34) = 18.61$ | 0.0001 | Fentanyl: Males vs. Females $p=0.0012$ |
| | | Treatment | $F (1, 34) = 5.996$ | 0.0196 | Males: Saline vs. Fentanyl $p<0.0001$ |
| | | | | | Females: Saline vs. Fentanyl $p=0.1499$ |
| Figure 2F | Wilcoxon test | Males Saline Post vs. Pre | -10 | 0.5469 | n/a |
| | | Males Fentanyl Post vs. Pre | 55 | 0.002 | |
| | | Females Saline Post vs. Pre | -9 | 0.6523 | |
| | | Females Fentanyl Post vs. Pre | 30 | 0.2061 | |
| **Figure 3** | | | | | |
| Figure 3E | Two-way ANOVA | Interaction | $F (1, 11) = 0.02158$ | 0.8859 | n/a |
| | | Treatment | $F (1, 11) = 3.647$ | 0.0826 | |
| | | Sex | $F (1, 11) = 0.02158$ | 0.8859 | |
| Figure 3G | Two-way ANOVA | Interaction | $F (1, 14) = 0.08392$ | 0.7763 | n/a |
| | | Treatment | $F (1, 14) = 52.94$ | <0.0001 | |

| | | | | | |
|---|---|---|---|---|---|
| | | Sex | $F (1, 14) = 0.07158$ | 0.7929 | |
| **Figure 4** | | | | | |
| Figure 4B | Two-way ANOVA | Interaction | $F (1, 11) = 1.833$ | 0.203 | n/a |
| | | Treatment | $F (1, 11) = 1.282$ | 0.2817 | |
| | | Sex | $F (1, 11) = 1.833$ | 0.203 | |
| Figure 4D | Two-way ANOVA | | | | Uncorrected Fisher's LSD post hoc |
| | | Interaction | $F (1, 12) = 5.278$ | 0.0478 | Saline: Males vs. Females $p=0.9367$ |
| | | Treatment | $F (1, 12) = 23.96$ | 0.0004 | Fentanyl: Males vs. Females $p=0.0070$ |
| | | Sex | $F (1, 12) = 5.278$ | 0.0595 | Males: Saline vs. Fentanyl $p=0.0002$ |
| | | | | | Females: Saline vs. Fentanyl $p=0.0967$ |
| **Figure 5** | | | | | |
| Figure 5C | Repeated measures two-way ANOVA | Sex x Treatment | $F (1, 22) = 1.107$ | 0.3042 | n/a |
| | | Sex | $F (1, 22) = 1.499$ | 0.2338 | |
| | | Treatment | $F (1, 22) = 20.12$ | 0.0002 | |
| | | Subject | $F (22, 22) = 8.750$ | <0.0001 | |
| Figure 5D | Repeated measures two-way ANOVA | Sex x Treatment | $F (1, 22) = 0.1668$ | 0.6869 | n/a |
| | | Sex | $F (1, 22) = 0.09953$ | 0.7554 | |
| | | Treatment | $F (1, 22) = 4.124$ | 0.0545 | |
| | | Subject | $F (22, 22) = 58.79$ | <0.0001 | |
| Figure 5E | Repeated measures two-way ANOVA | Sex x Treatment | $F (1, 25) = 0.1227$ | 0.729 | n/a |
| | | Sex | $F (1, 25) = 0.2535$ | 0.619 | |
| | | Treatment | $F (1, 25) = 41.26$ | <0.0001 | |
| | | Subject | $F (25, 25) = 10.83$ | <0.0001 | |
| Figure 5F | Repeated measures | Sex x Treatment | $F (1, 25) = 0.7483$ | 0.3952 | n/a |

| | | | | |
|---|---|---|---|---|
| | two-way ANOVA | Sex | $F (1, 25) = 2.629$ | 0.1175 |
| | | Treatment | $F (1, 25) = 19.82$ | 0.0002 |
| | | Subject | $F (25, 25) = 6.315$ | <0.0001 |

**Table S2: Statistics for Supplemental Figures**

| Figure | Test | Effects | F-Statistics/T-statistics | P value | Post hoc |
| --- | --- | --- | --- | --- | --- |
| **Figure S1** | | | | | |
| Figure S1A | Three-way ANOVA | Conditioning Day | $F (1.725, 69.01) = 0.9354$ | 0.3852 | n/a |
| | | Sex | $F (1, 40) = 13.34$ | 0.0007 | |
| | | Treatment | $F (1, 40) = 0.3182$ | 0.5759 | |
| | | Conditioning day x Sex | $F (1.725, 69.01) = 2.285$ | 0.1167 | |
| | | Conditioning Day x Treatment | $F (1.725, 69.01) = 0.3986$ | 0.6424 | |
| | | Sex x Treatment | $F (1, 40) = 0.5992$ | 0.4434 | |
| | | Conditioning Day x Sex x Treatment | $F (1.725, 69.01) = 1.469$ | 0.2377 | |
| Figure S1B | Two-way ANOVA | Interaction | $F (1, 40) = 0.6328$ | 0.431 | n/a |
| | | Treatment | $F (1, 40) = 22.47$ | <0.0001 | |
| | | Sex | $F (1, 40) = 2.048$ | 0.1601 | |
| Figure S1C | Wilcoxon test | Males Saline Post vs. Pre | -1 | >0.9999 | n/a |
| | | Females Saline Post vs. Pre | 7 | 0.8394 | |
| | | Females Fentanyl Post vs. Pre | 64 | 0.002 | |
| | Paired t-test | Males Fentanyl Post vs. Pre | $t=5.216, df=10$ | 0.0004 | |
| **Figure S2** | | | | | |
| Figure S2A | Three-way ANOVA | Conditioning Day | $F (1.815, 61.71) = 24.56$ | <0.0001 | n/a |
| | | Sex | $F (1, 34) = 21.64$ | <0.0001 | |
| | | Treatment | $F (1, 34) = 2.949$ | 0.095 | |
| | | Conditioning day x Sex | $F (1.815, 61.71) = 3.102$ | 0.0568 | |

| | | | | | |
|---|---|---|---|---|---|
| | | Conditioning Day x Treatment | $F (1.815, 61.71) = 7.341$ | 0.0019 | |
| | | Sex x Treatment | $F (1, 34) = 0.9334$ | 0.3408 | |
| | | Conditioning Day x Sex x Treatment | $F (1.815, 61.71) = 1.596$ | 0.2124 | |
| Figure S2B | Two-way ANOVA | | | | Uncorrected Fisher's LSD post hoc |
| | | Interaction | $F (1, 34) = 5.235$ | 0.0285 | Saline: Males vs. Females $p=0.9069$ |
| | | Treatment | $F (1, 34) = 18.46$ | 0.0001 | Fentanyl: Males vs. Females $p=0.0011$ |
| | | Sex | $F (1, 34) = 6.068$ | 0.019 | Males: Saline vs. Fentanyl $p<0.0001$ |
| | | | | | Females: Saline vs. Fentanyl $p=0.1535$ |
| Figure S2C | Wilcoxon test | Males Saline Post vs. Pre | -10 | 0.5469 | n/a |
| | | Males Fentanyl Post vs. Pre | 55 | 0.002 | |
| | | Females Saline Post vs. Pre | -9 | 0.6523 | |
| | | Females Fentanyl Post vs. Pre | 30 | 0.2061 | |
| **Figure S3** | | | | | |
| Figure S3C | Two-way ANOVA | | | | Uncorrected Fisher's LSD post hoc |
| | | Interaction | $F (1, 29) = 5.014$ | 0.033 | Saline: Males vs. Females $p=0.8447$ |
| | | Treatment | $F (1, 29) = 83.73$ | <0.0001 | Fentanyl: Males vs. Females 0.0025 |

| | | | | | |
|---|---|---|---|---|---|
| | | Sex | $F (1, 29) = 6.323$ | 0.0177 | Males: Saline vs. Fentanyl $p<0.0001$ |
| | | | | | Females: Saline vs. Fentanyl $<0.0001$ |
| Figure S3D | Two-way ANOVA | Interaction | $F (1, 11) = 0.4616$ | 0.5109 | n/a |
| | | Treatment | $F (1, 11) = 4.595$ | 0.0553 | |
| | | Sex | $F (1, 11) = 1.806$ | 0.2061 | |
| Figure S3E | Two-way ANOVA | Interaction | $F (1, 14) = 0.005688$ | 0.9409 | n/a |
| | | Treatment | $F (1, 14) = 53.04$ | $<0.0001$ | |
| | | Sex | $F (1, 14) = 0.0005460$ | 0.9817 | |
| **Figure S4** | | | | | |
| Figure S4C | Two-way ANOVA | | | | Uncorrected Fisher's LSD post hoc |
| | | Interaction | $F (1, 27) = 5.589$ | 0.0255 | Saline: Males vs. Females $p=0.5012$ |
| | | Treatment | $F (1, 27) = 22.34$ | $<0.0001$ | Fentanyl: Males vs. Females $p=0.0103$ |
| | | Sex | $F (1, 27) = 1.841$ | 0.186 | Males: Saline vs. Fentanyl $p<0.0001$ |
| | | | | | Females: Saline vs. Fentanyl $p=0.1323$ |
| Figure S4D | Two-way ANOVA | | | | n/a |
| | | Interaction | $F (1, 11) = 1.929$ | 0.1923 | |
| | | Treatment | $F (1, 11) = 1.150$ | 0.3065 | |
| | | Sex | $F (1, 11) = 0.3473$ | 0.5676 | |
| Figure S4E | Two-way ANOVA | | | | Uncorrected Fisher's LSD post hoc |
| | | Interaction | $F (1, 12) = 5.278$ | 0.0404 | Saline: Males vs. Females $p>0.9999$ |

| | | | | | |
|---|---|---|---|---|---|
| | | Treatment | $F (1, 12) = 23.96$ | 0.0004 | Fentanyl: Males vs. Females $p=0.0045$ |
| | | Sex | $F (1, 12) = 5.278$ | 0.0404 | Males: Saline vs. Fentanyl $p=0.0001$ |
| | | | | | Females: Saline vs. Fentanyl $p=0.1095$ |
